# Prefrontal IT neurons drive cross-hemispheric postsynaptic scaling in dorsomedial striatum

**DOI:** 10.64898/2026.12.25.776754

**Authors:** Swati Gupta, Alexander Tielemans, Christopher A. Guevara, Nathaniel Westneat, George W. Huntley, Deanna L. Benson

## Abstract

Cognitive functions of striatum utilize bilateral activity through reentrant cortico-basal ganglia loops. Interhemispheric imbalances in activity contribute to many disorders, yet how they are perceived and adjusted is unknown. Here, we show that mPFC corticostriatal neurons bilaterally adjust the strength of mEPSCs in direct-projecting striatal projection neurons (dSPNs) in response to sustained perturbations in dSPN activity. Such adjustments are cell-type specific and adhere to a multiplicative scaling factor, but they do not conform to expectations for postsynaptic homeostasis, as the direction of scaling either magnifies or counters the direction of activity depending on whether the perturbation is unilateral or bilateral. dSPN scaling is driven in both hemispheres by cortical IT neurons, which can adjust synaptic strength across hemispheres. In a Parkinson’s mouse model with cognitive deficits this form of plasticity fails. Thus, IT neurons sense and balance activity bilaterally in striatum, abnormalities in which could contribute to cognitive impairment.

## INTRODUCTION

Prefrontal corticostriatal circuits support cognitive flexibility, impulse control and goal-directed behaviors. Deficits in these capabilities are common to many neurological and psychiatric disorders. Homologous prefrontal-striatal networks support these behaviors in humans and rodents which enable mechanistic investigation across species^1,2^. At a cellular level, reward-based learning and task-switching employ bidirectional Hebbian plasticity mechanisms at corticostriatal synapses ^3–5^ that become abnormally unidirectional in many disease-associated states^6–9^. Such findings point toward a common vulnerability in the adaptive mechanisms that normally maintain corticostriatal synaptic strength within an optimal operating range, yet the mechanisms which preserve optimal dynamic range in striatal circuits are poorly understood.

Homeostatic adaptation mechanisms counterbalance persistent changes in neural activity and enable stable information flow through multi-synaptic circuits^10^. In dissociated cultures of cortical neurons, experimentally increasing activity for 48 hours decreases (downscales) mEPSC strength multiplicatively, while conversely, decreasing activity increases (upscales) mEPSC strength^11^. Such counterbalancing actions are also observed *in vivo*. For example, in response to visual deprivation, excitatory synapse amplitudes in visual cortex increase in strength multiplicatively^12,13^. Whether corticostriatal synapses similarly utilize synapse scaling as an adaptive mechanism is not known.

Homeostatic plasticity is best understood in the context of sensory circuits that rely mainly on feedforward, hierarchical networks. By contrast, the basal ganglia comprise a series of reentrant loops centered on two classes of striatal spiny projection neurons (SPNs) that, through their multisynaptic pathways, facilitate (direct, or dSPNs) or suppress (indirect, or iSPNs) cortical activity^14,15^. SPNs are innervated by corticostriatal intratelencephalic (IT) neurons and pyramidal tract (PT) neurons. The axons of IT neurons are limited to telencephalon but project to cortex and striatum bilaterally. The axons of PT neurons remain strictly ipsilateral, with axons that innervate striatum en route to distant targets in the brain stem via the pyramidal tract^16,17^. During learning and task performance, dSPNs and iSPNs are coactivated by cortical and other inputs^18^, but they contribute to behavior through partially distinct mechanisms. For example, long term potentiation and depression recruit different molecular signaling pathways at corticostriatal synapses in dSPNs and iSPNs^6,19,20^, and selective activation of IT neurons projecting to dSPNs is sufficient to support goal-directed learning^1,21^. Likewise, many neurological and psychiatric disorders preferentially target one or the other SPN population. Recognition of these distinctions has motivated extensive investigation comparing SPN subtype-specific activity and plasticity^6,8,22–25^. Considerably less attention has been paid to how cortical activity impacting striatal circuits is coordinated across hemispheres. This may be due in part to a greater experimental focus on dorsolateral striatum and its inputs from sensory and motor regions that are lateralized, while the DMS receives input from prefrontal cortical regions that exhibit some of the strongest interhemispheric connectivity^26–28^. Consistent with this anatomical organization, goal-directed learning depends on prefrontal cortical activity in both hemispheres^1^. These observations suggest that interhemispheric coordination may be particularly important for DMS function, yet the mechanisms that balance activity across hemispheres remain poorly understood.

Here we used anatomical, chemogenetic, and functional approaches to identify mechanisms by which the strength of prefrontal corticostriatal synapses onto ipsilateral or contralateral dSPNs or iSPNs adapts to sustained manipulations of dSPN or corticostriatal neuronal activity. We find that mEPSCs in dSPNs scale multiplicatively with the direction of adaptation mirrored across hemispheres. Such adaptation in dSPNs in either hemisphere is driven by IT neurons, but not from ipsilaterally projecting PT neurons. Adaptive mechanisms are employed selectively in dSPNs, as iSPN activity is unchanged. Additionally, in mice expressing a Parkinson’s gene mutation that display deficits in goal-directed learning^29^, dSPN adaptation was dysfunctional, with dSPNs unable to downscale. Together these data support a model in which IT neurons in frontal cortex serve as cross-hemispheric comparators of striatal circuit activity, driving a coordinated response in recipient dSPNs that scales synaptic strength accordingly. They also reveal a previously unrecognized vulnerability of circuit-based synaptic adaptive mechanisms that may underlie striatally based cognitive or other deficits in a variety of neurodegenerative or psychiatric disorders.

## RESULTS

### Activation of eDREADDs enhances, and iDREADDs suppresses, dSPN excitability

We used chemogenetics to selectively enhance or suppress dSPN excitability, a hallmark of DREADD function^30^. We first confirmed the effectiveness of this strategy in DMS dSPNs. AAV packaged, Cre-dependent hM3Dq (eDREADD)-mCherry or hM4Di (iDREADD)-mCherry was injected into DMS of Drd1a-Cre mice (Suppl. Fig. 1b, d), which in dorsal striatum express Cre recombinase only in dSPNs^31^. After three weeks to permit viral expression, we used whole-cell recordings from mCherry-labeled dSPNs in acute slices before and after wash-in of DREADD ligand JHU37160 (J60)^32^ to assess the impact of DREADD activation on membrane excitability. As expected, J60-activation of eDREADD expressing dSPNs significantly reduced rheobase (**Fig. 1a, b**) raised resting membrane potential (**Fig. 1c**) and increased the number of action potentials generated in response to increasing current injections (**Fig. 1d**). Conversely, in iDREADD expressing dSPNs, J60 significantly increased rheobase (**Fig. 1e, f**), lowered resting membrane potential (**Fig. 1g**) and reduced numbers of action potentials generated in response to increasing current injections (**Fig. 1h**). In dSPNs expressing tdTomato alone, J60 had no significant effect on any of these parameters (**Fig. 1i -I**). We also examined expression of the immediate early gene cFos in tissue sections through DMS as a proxy marker for activity in eDREADD- or iDREADD-expressing dSPNs in mice that were perfused 90 minutes following J60 or saline injection. Consistent with the electrophysiology described above, in eDREADD-expressing mice there was an increase in mCherry expressing neurons labeled for cFos in J60 compared to saline injected control conditions (**Fig. 1m, o**) and in iDREADD-expressing mice there were few mCherry-neurons that were also labeled for cFos in either J60 or saline control conditions (**Fig. 1n, o**). Together, these data affirm that eDREADD activation enhances, and iDREADD activation suppresses, neuronal excitability in DMS dSPNs.

**Figure 1.**
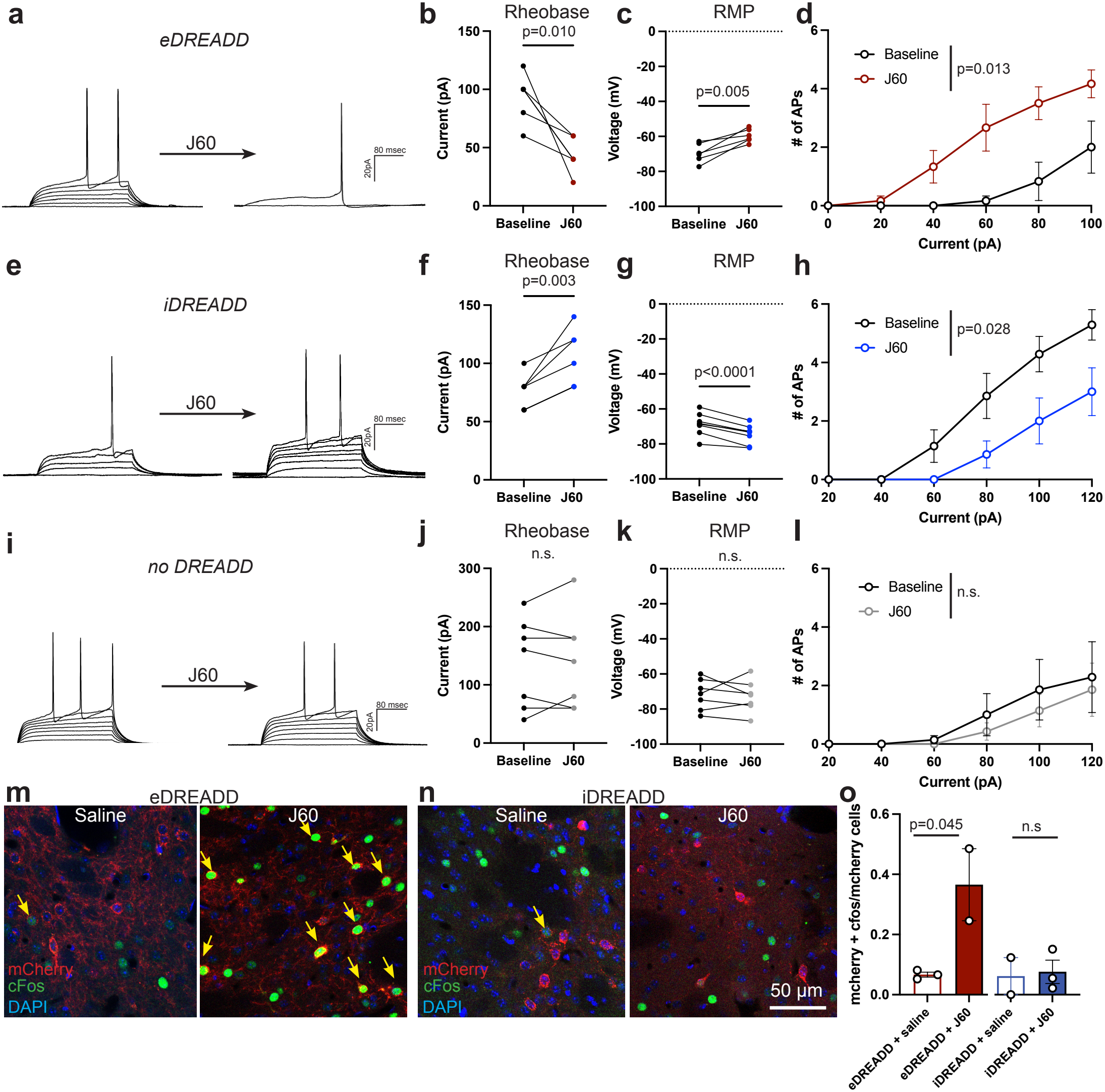
Validation of J60-activation of e- and i-DREADDs in dSPNs. **a)** Representative traces of whole-cell current-clamp recordings from dSPNs in acute striatal slices (P60) show spikes generated with increasing 20pA current steps in dSPNs expressing eDREADD-mCherry at baseline and following acute application of J60 (5µM; **Suppl Fig. 1**). **b**) Change in rheobase, (**c**) resting membrane potential (RMP), and (**d**) f-I curve under the same conditions as (**a**). **e - h**) As above for iDREADD-expressing dSPNs before and after application of J60. **i - l**) As above, for tdTomato-labeled dSPNs expressing no DREADD (Drd1Cre; Ai14 Cre reporter). **m**, In vivo validation of circuit engagement. Cre-dependent e- (**m**) or i-(**n**) DREADD (mCherry) was expressed in DMS of adult Drd1a-Cre mice. DREADDs were activated by IP injection of J60 (0.1mg/kg) or saline; mice were perfused 90 min later and brain sections were immunostained for c-Fos. Confocal images show DREADD-mCherry (red), cFos (green), and DAPI (blue). c-Fos/DREADD co-localization (yellow arrows). **o**) Bar graph compares number of DREADD-mCherry cells labeled for c-Fos across conditions; unpaired t-test, n = 2 - 3 mice per condition. **b, c, f, g, j** (p = 0.788) **, k** (p = 0.728): paired t-test; 6 - 7 neurons/3 to 4 mice per group. **d, h, l**) 2-way ANOVA, values in Suppl. Table 2, main effect of J60 shown, n = 6 - 7 neurons/3 to 4 mice per group. Significant p values shown in panels.

### mEPSC amplitudes scale multiplicatively but non-cell autonomously in response to sustained manipulation of dSPN activity

Based on prior work^33^, we activated DREADDs expressed by dSPNs chronically in mice by adding J60 to saccharin-sweetened drinking water (abbreviated “control water”; to mask the taste). We confirmed that medicated control water was consumed at rates similar to those of untreated water, that mice maintained a healthy weight, and because high doses of J60 can produce anxiety-like effects, we also confirmed that the dose we used had no significant impact on anxiety-like behavior (**Extended Fig. 2a - g**). We then tested the effect of 48h dSPN activation on synaptic activity in mice expressing eDREADD unilaterally in DMS (**Fig. 2a**) using whole cell recordings in acute slices. Mean mEPSC amplitudes increased significantly in eDREADD-expressing dSPNs from J60-treated mice compared to control (**Fig. 2b, e**). When amplitudes were plotted as a cumulative distribution function, the entire curve shifted to the right in J60-treated mice compared to control (**Fig. 2c,** K-S test, Suppl. Table 1). There were no significant effects on mEPSC frequency (**Fig. 2d, e**), and J60 exposure in the absence of DREADD expression produced no significant effect on mEPSC amplitude or frequency in dSPNs (**Extended Fig. 2h - j**).

**Figure 2.**
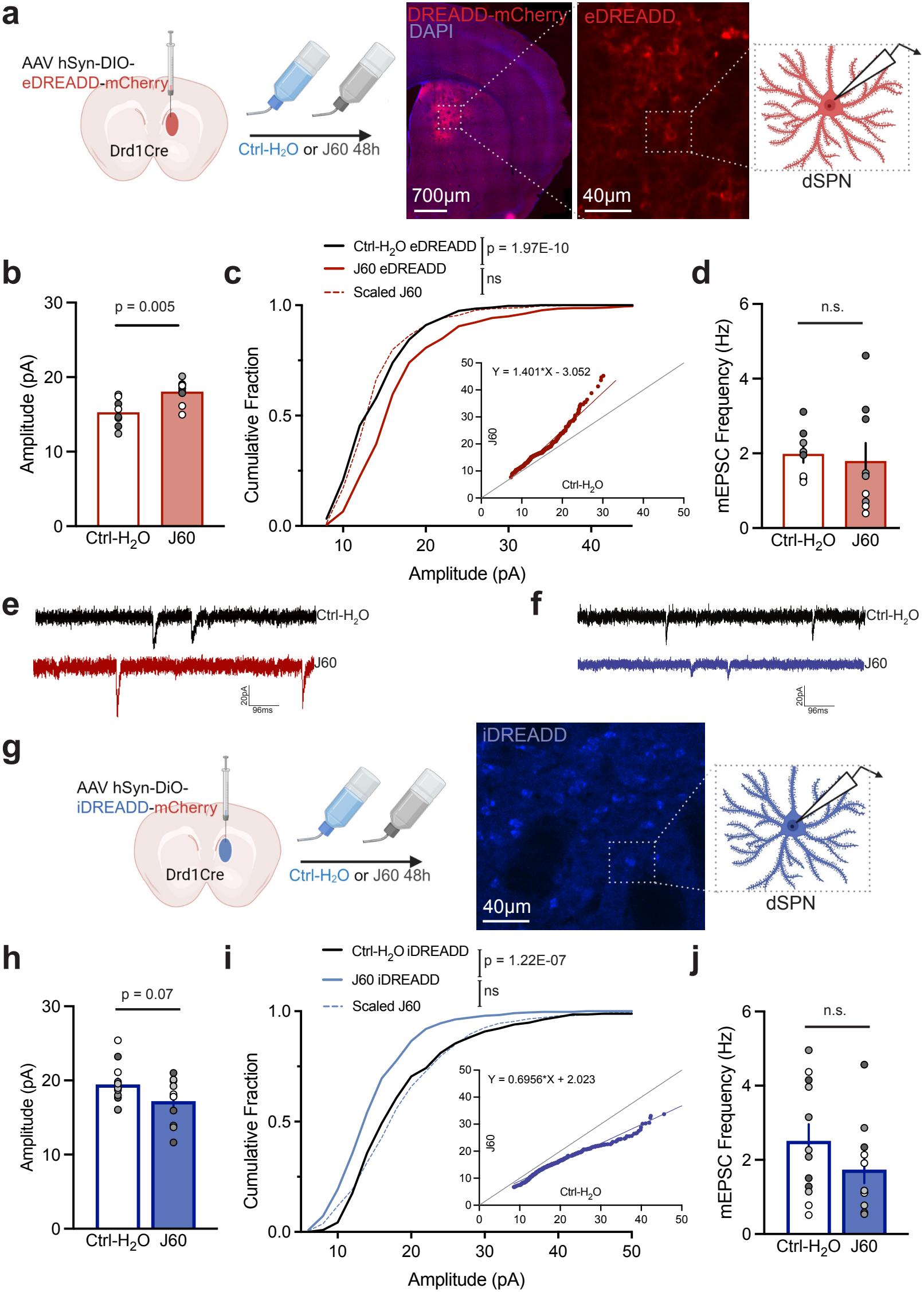
Multiplicative shifts in synaptic strength in response to sustained dSPN activation or suppression. (**a**) Strategy employed for sustained activation of dSPNs. Schematics show injection site, timing and recording target; fluorescence images, show DREADD-mCherry expression in medial striatum (red, left, DAPI, blue) and at higher magnification (right), the labeled cells that were targeted for recording mEPSCs (in ACSF containing 10μM gabazine, 50μM AP5 and 0.1μM TTX at -70mV). **b**, Bar graph/scatterplot of mean mEPSC amplitudes from J60-treated (red bar) compared to Ctrl-H_2_O (white bar; unpaired t-test). **c**, Cumulative frequency distribution of mEPSC amplitudes from J60-treated (solid red) and Ctrl-H_2_O (black). Data were ranked and fit with a linear regression function (inset, red dots and line, line of identity in gray) that was applied to the J60 data (dotted red line; K-S test). **d**, Bar graph/scatterplot of mEPSC frequency (unpaired t-test, p = 0.74). **e** and **f**, Representative current traces for **a** - **d** (**e**) and for **g** - **j** (**f**). **g**, Strategy as in (**a**) using iDREADDs. **h**, Bar graph/scatterplot of mean mEPSC amplitudes of J60-treated iDREADD expressing dSPNs (blue) and Ctrl-H_2_O/iDREADD expressing controls (white) (unpaired t-test). **h**, Cumulative frequency distribution of mEPSC amplitudes (solid blue, J60 vs. black, Ctrl-H_2_O,); inset shows data fit to linear regression function, scaled J60, dotted blue vs. Ctrl-H_2_O black (K-S test). **j,** Bar graph/scatterplot of mEPSC frequency (unpaired t-test, p = 0.20). **b - d:** n = 8 - 9 cells/3 mice/treatment; **h - j**; n = 11-12 cells/4 mice/treatment. Different shaded dots in scatterplots correspond to mice; significant and trending p values indicated in panels. Linear regression values, Suppl. Table 1.

If dSPN activation increases mEPSC amplitudes, then dSPN suppression would be expected to decrease amplitudes. To test this, we repeated the experiment by activating iDREADDs expressed in dSPNs (**Fig. 2g**). Mean mEPSC amplitudes showed a downward trend (p = 0.07) (**Fig. 2f,h**), and the cumulative distribution plots showed a significant leftward shift in J60-treated mice compared to control (**Fig. 2i,** K-S test). There was no significant effect on mEPSC frequency (**Fig. 2f, j**).

That a dSPN would increase or decrease the strength of its glutamatergic synapses in response to a sustained manipulation is consistent with what is observed in classical models of postsynaptic homeostatic scaling, but the direction of adaptation is paradoxically opposite to what would be anticipated based on cortical or hippocampal homeostatic adjustments to activity^34^. To explore this further, we asked whether the upward or downward shifts in strength were multiplicative, a property associated with synapse scaling that implies that synapse strength is adjusted up or down across the entire neuron while preserving relative differences in strength between synapses on that neuron. To test this, we first used the most widely adopted method for defining such shifts^11,35,36^ in which rank-ordered control amplitudes were plotted against rank-ordered J60 amplitudes, a linear function was fitted to the data (insets in **Fig. 2c, i**), and the function was then applied to the J60 data. The transformed cumulative distribution plots produced by this approach (dotted lines in Fig. **2c and i**) closely aligned with the control data (solid black line) and were not significantly different (K-S test), consistent with multiplicative scaling (Methods, Suppl. Table 1). To confirm this interpretation we re-analyzed the data using a second approach that considers that some small amplitude data could be missed as they drop below a floor of detection and identifies a single multiplicative factor, k^37^. This approach also yielded outcomes that are consistent with a multiplicative shift (Suppl. Table 1). This indicates that dSPNs can upscale or downscale their synapse strength multiplicatively in response to sustained manipulations of their activity, but the direction of the response paradoxically moves in parallel to the manipulation (i.e. upscales with eDREAAD, downscales with iDREADD) and is therefore unlikely to be a cell autonomous, homeostatic response.

### dSPN suppression has no impact on adjacent iSPN mEPSCs or dSPN mIPSCs

If this form of scaling is driven by recurrent cortico-basal ganglia network activity, then iSPNs sitting adjacent to activity-manipulated dSPNs would be expected to respond similarly as they receive overlapping cortical inputs^38,39^. To examine this, mice unilaterally expressing iDREADD in dSPNs were administered J60 or control water for 48h followed by whole-cell recordings of mEPSCs from (mCherry-negative) presumptive iSPNs within the center of the injection site (**Extended Fig. 2k**). SPN identity was confirmed by their characteristic firing pattern in response to depolarizing current steps^40,41^. There were no significant effects of dSPN suppression on mean mEPSC amplitude or frequency recorded from adjacent, uninfected iSPNs compared to controls (**Extended Fig. 2l, m)**, indicating that mEPSC downscaling in dSPNs is not shared with neighboring, unmanipulated iSPNs.

We also investigated the possibility that suppressing activity in dSPNs would prompt changes in GABAergic inhibitory drive. To test this, we recorded miniature inhibitory postsynaptic currents (mIPSCs) from iDREADD-expressing dSPNs (**Extended Fig. 2k**). No significant differences in mIPSC amplitude or frequency were observed between J60-treated and control mice (**Extended Fig. 2n, o)**. These data show that activity-mediated dSPN synaptic scaling is limited to excitatory synapses on dSPNs.

### Suppressing dSPN activity unilaterally drives downscaling in dSPNs both ipsilaterally and contralaterally

The synaptic scaling that occurs in response to unilateral dSPN manipulation runs in a direction that is opposite to what would be expected from a cell autonomous, homeostatic response. We asked whether the direction of the response emerges as a circuit-based effort to counter the unilateral manipulation—to keep the two hemispheres in balance. In the context of cortico-basal ganglia loops, communication across hemispheres is largely limited to corticostriatal IT neurons (**Fig. 3a, b**). In frontal cortical areas, IT neurons generate mirrored terminal arbors in homotypic fields locally and across the callosum^28,42–45^. Similarly, IT neurons project to ipsilateral striatum and send branches across the callosum to form terminal arbors that appear to be spatially mirrored contralaterally (**Fig. 3a**)^28^. To confirm this is the case for prelimbic IT neurons, we projected 3d reconstructions of ipsilateral and contralateral striatal axon arbors emerging from individual prelimbic IT neurons into the same coordinate space using data downloaded from the MouseLight database^45^. Ipsilateral arbors were more extensive than contralateral ones, but they occupied largely overlapping regions **(Fig. 3c - e)**. Based on such bilateral symmetry in the anatomy of IT terminal fields, we asked whether unmanipulated dSPNs occupying a mirrored space on the side opposite to that containing manipulated dSPNs would also exhibit scaling responses that mirrored those of the manipulated dSPNs. To test this, we expressed Cre-dependent iDREADDs unilaterally in Drd1-Cre-expressing dSPNs and injected a Cre-dependent eGFP at the homotypic site contralaterally. After time for expression, we administered J60 or control water for 48h and recorded mEPSCs from unmanipulated, eGFP-expressing dSPNs (**Fig. 3f**). Mean mEPSC amplitudes were reduced significantly and scaled down multiplicatively in contralateral eGFP-dSPNs, similar to what we observed in iDREADD-expressing dSPNs from J60-treated mice compared to control (cf. **Fig. 3f-i** vs. **Fig. 2g-j**, Suppl. Table 1). There were no differences between groups in mEPSC frequency (**Fig. 3i**). These data suggest that crossed IT projections may confer an adaptive, scaling response upon unmanipulated dSPNs that is indistinguishable from the adaptive responses of manipulated dSPNs.

**Figure 3.**
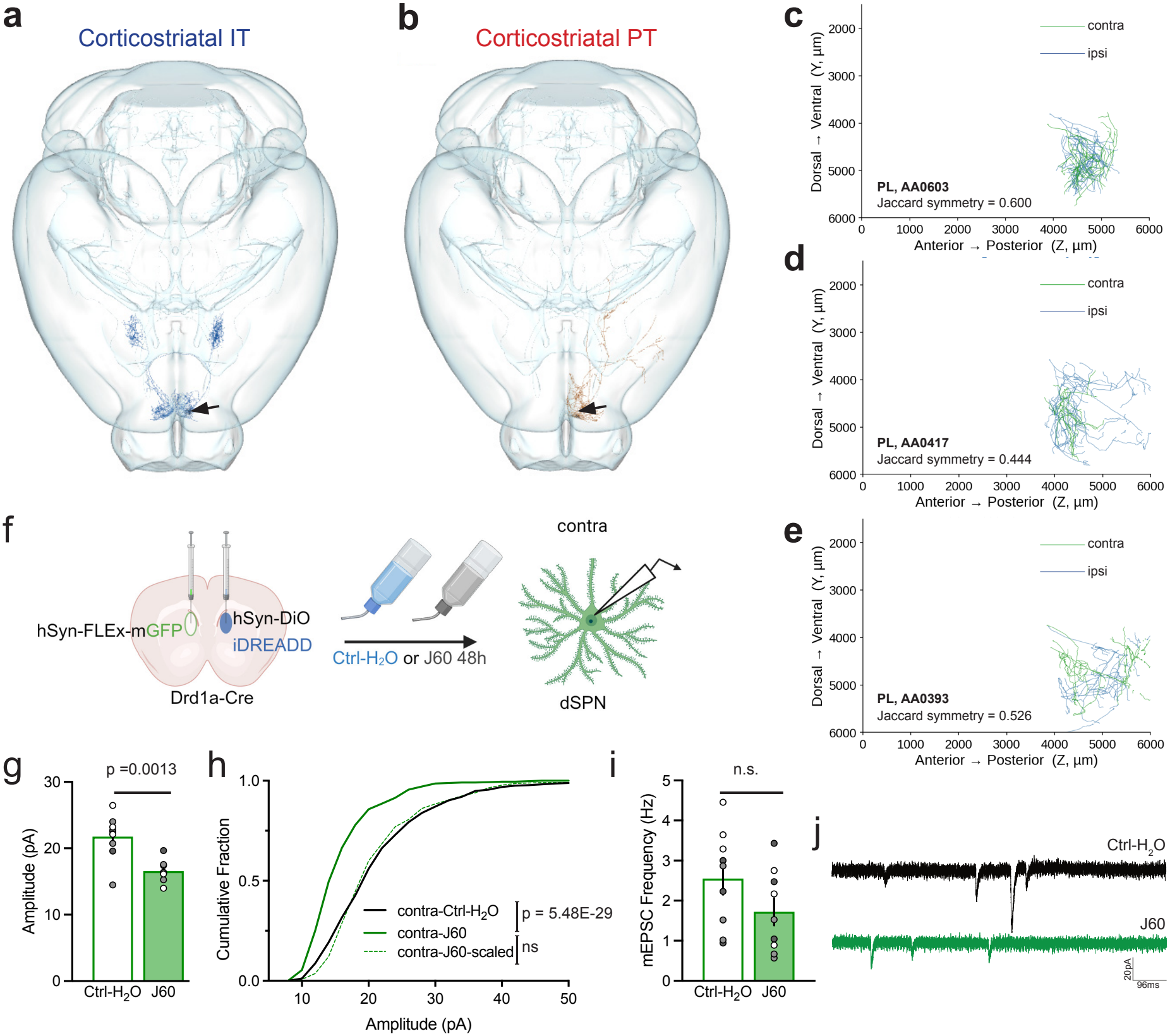
Suppressed dSPNs share responses with their contralateral counterparts. **a**, Tracing of filled and reconstructed corticostriatal IT neuron in area PL projecting to contralateral cortex, ipsilateral and contralateral striatum (arrow marks cell body, from MouseLight NeuronBrowser, Janelia Research Campus (ml-neuronbrowser.janelia.org). Winnubst et al. (2019) Cell 179:268–281^45^). **b**, Similar tracing of a PT neuron in area PL shows axon remaining ipsilateral through its trajectory (arrow marks cell body). **c - e**, Striatal arbors from filled PL-IT corticostriatal neurons (registered to the Allen Mouse Brain Common Coordinate Framework (CCFv3) and taken from the same database) were projected into the same xy space to assess their overlap visually. Each dot equals one axon node (see methods). Ipsilateral (blue) projections were more extensive than contralateral (green), but arbors (**c**, **d**, **e**) occupy similar coordinate space. Graph names correspond to neuron names. Jaccard symmetry calculation: |ipsi voxel set ∩ contra voxel set|/ |ipsi voxel set U contra voxel set|. **f**, Schematic outlines the approach in which iDREADD was expressed in dSPNs of right DMS (blue) and Cre-dependent eGFP, in dSPNs at the equivalent site in left, contralateral DMS of Drd1-Cre mice. mEPSCs were recorded from eGFP labeled (iDREADD negative) contralateral dSPNs (green) after 48h of J60 or Ctrl-H_2_O. **g**, Mean mEPSC amplitude (unpaired t-test) and **h**, cumulative distribution plot of amplitudes (solid green (J60) vs. black (Ctrl-H_2_O), and scaled (dotted green curve), K-S tests. Linear regression values in Suppl. Table 1. **i**, Mean mEPSC frequency (unpaired t-test, p = 0.137). n=9 -12 cells/3 mice/treatment. **j** Current trace examples from eGFP expressing dSPNs in Ctrl-H_2_O and J60 treated mice.

### Contralateral cortical input is necessary to drive scaling in unmanipulated dSPNs

The data so far suggest a model in which manipulating activity of dSPNs on one side impacts, through recurrent networks, corticostriatal neurons that then exert a final, top-down influence on adaptation in dSPNs on both sides. One prediction of this model would be that suppressing the activity of cortical neurons simultaneously with ipsilateral dSPN suppression would occlude the adaptation observed in untreated contralateral dSPNs (i.e. **Fig. 3g**). To test this, we expressed Cre-dependent iDREADD unilaterally in dSPNs and on the same side of the brain we used CaMKII-iDREADD to target cortical pyramidal neurons in L5 of prelimbic cortex (PL). After 48h of J60 or control water administration, we recorded mEPSCs from contralateral, unmanipulated eGFP-expressing dSPNs in the homotypic location and from ipsilateral iDREADD expressing dSPNs (**Fig. 4a**, Suppl. Fig. 1a,b). Consistent with the model, mean mEPSC amplitudes of eGFP-expressing dSPNs contralateral to the iDREADD-expressing cortical neurons were unchanged compared to controls (**Fig. 4b, e**) and there was no leftward multiplicative shift in the cumulative distribution plot of amplitudes (**Fig. 4d**, Suppl. Table 1), which together suggest that IT neurons control adaptation in contralateral dSPNs (cf. **Fig. 3g**). There were no changes in mEPSC frequency, as expected (**Extended Fig. 4a**). In contrast, when we recorded from ipsilateral iDREADD-expressing dSPNs, we found that both mean mEPSC amplitude and frequency of ipsilateral iDREADD-expressing dSPNs were reduced significantly (**Fig. 4b, e, Extended Fig. 4a**), with a significant leftward shift in the cumulative distribution plot of J60-treated iDREADD-dSPNs amplitudes that scaled multiplicatively (**Fig. 4c**, Suppl. Table 1). These data show that contralateral projections from cortical neurons are necessary for driving dSPN downscaling.

**Figure 4.**
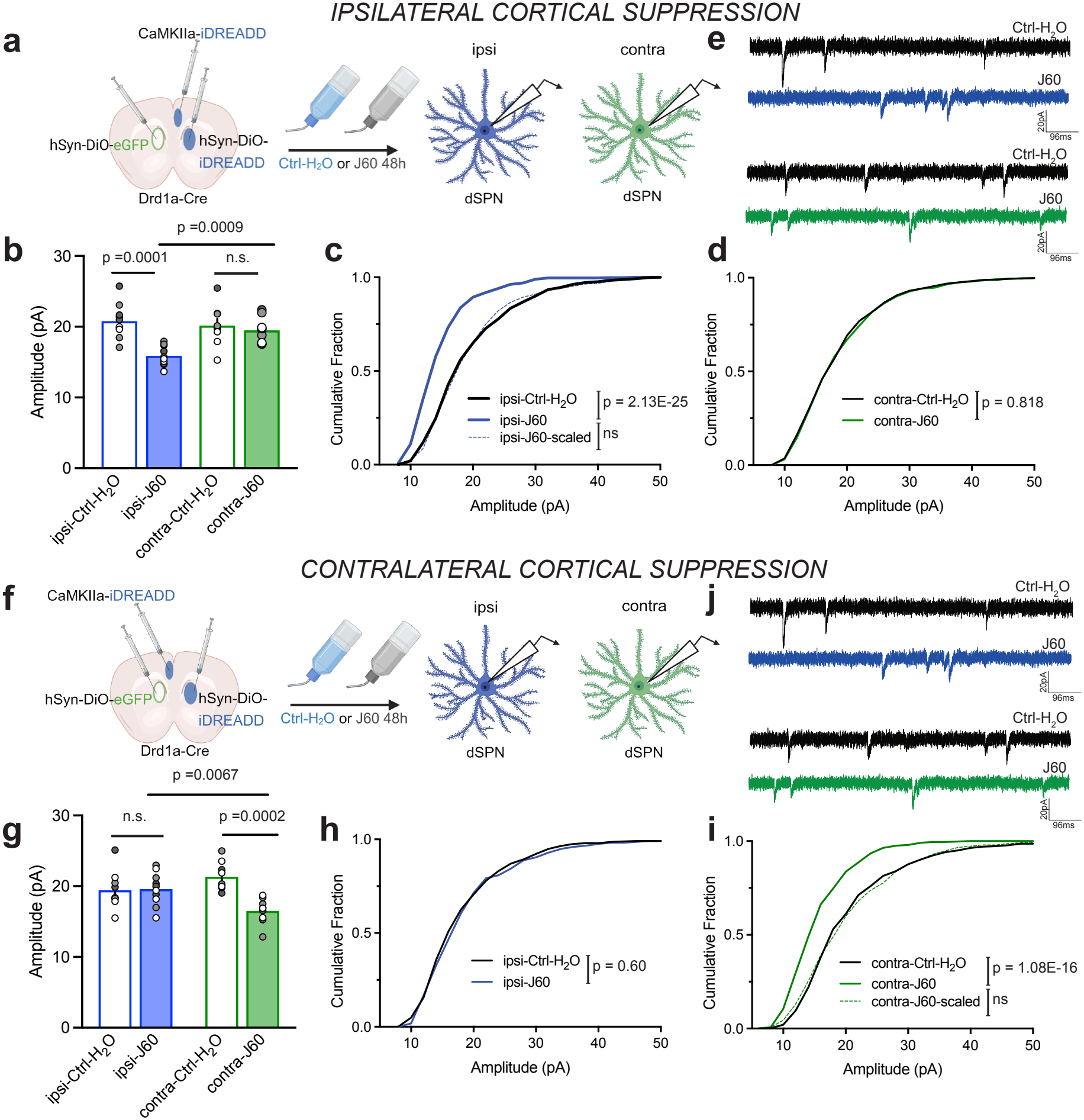
Contralateral cortical suppression blocks dSPN scaling. **a**, Schematic outlines the approach for suppressing PL cortical output ipsilateral to the site of dSPN suppression in DMS (blue). Cre-dependent eGFP was expressed at the same A-P and D-V coordinates, contralateral to DMS (Suppl. Fig. 1a, b). **b**, Bar graph/scatterplot shows mean amplitudes are reduced in ipsilateral J60 (blue) relative to control, but contralateral reduction (green) is blocked (2-way ANOVA, Suppl. Table 2, p values, Fisher’s posthoc test). **c**, iDREADD expressing dSPNs show multiplicative downscaling black vs blue vs. blue dashed (K-S test; Suppl. Table 1). **d**, Cumulative distribution plot shows no shift in contralateral-dSPNs compared to Ctrl-H_2_O (K-S test; Suppl. Table 1). **e**, Current trace examples from ipsilateral (blue) and contralateral (green) dSPNs from Ctrl-H_2_O and J60-treated mice. **f**, Schematic shows the same approach as in (**a**) except cortical outputs are suppressed in PL contralateral to the site of iDREADD suppression in dSPNs. **g**, Bar graph/scatterplot shows mean amplitudes fail to decrease in J60-treated mice in the suppressed, dSPNs (blue), while their unmanipulated counterparts show decreased mean amplitude (green) (2-way ANOVA, Suppl. Table 2, p values, Fisher’s post hoc test). **h**, Cumulative distribution plot of iDREADD expressing dSPN amplitudes (K-S test). **i**, Cumulative distribution plot of contralateral mEPSC amplitudes shows leftward, multiplicative shift (K-S test, black vs green; black vs dotted green; Suppl. Table 1). **j**, Current trace examples from ipsilateral (blue) and contralateral (green) dSPNs from Ctrl-H_2_O and J60-treated mice. n= 9 - 10 cells/3 mice/treatment; linear regression values in Suppl. Table 1; 2-way ANOVA, Suppl. Table 2.

As a further test, we repeated the experiment but swapped the site of cortical manipulation by suppressing activity in PL neurons contralateral to the site of dSPN manipulation (**Fig. 4f**). This swap inverted the outcomes. There was a significant iDREADD-mediated decrease in mEPSC amplitude in eGFP-expressing dSPNs (**Fig. 4g, j**) along with a significant, multiplicative leftward shift in J60 vs. control eGFP dSPNs (K-S tests, **Fig. 4 i**). The manipulated iDREADD-expressing dSPNs showed no significant effect of activity suppression on mEPSC amplitude or frequency compared to control (**Fig 4g, h, Extended Fig. 4b**). These data confirm the necessity of contralateral cortical activity to mediate iDREADD-induced downscaling.

### IT and PT neurons differentially drive dSPN synapse adaptation

We next asked whether manipulating IT neuron activity alone was sufficient to drive a postsynaptic scaling response in contralateral dSPNs. To test this, we selectively suppressed activity in IT neurons unilaterally. To target IT neurons, we injected a retrogradely transported AAV (AAVrg) expressing Cre-recombinase into the left DMS and a Cre-dependent AAV-iDREADD into contralateral (right) PL of Adora2a-eGFP mice, which express eGFP in all iSPNs^46^, and after recovery, administered J60 or control water for 48h (**Fig. 5a, Suppl. Fig. 1e**). There was a significant increase in mean mEPSC amplitude in eGFP-negative dSPNs on both sides of the brain with an effect size that was larger in contralateral than in ipsilateral neurons (**Fig. 5b, f, g**, Δ-contra = 4.311; Δ-ipsi =1.919). In both contralateral and ipsilateral dSPNs there was a significant rightward, multiplicative shift in the cumulative distribution plots of mEPSC amplitudes (K-S tests, **Fig. 5c, d**), consistent with upscaling. There were no changes in mEPSC frequency in dSPNs on either side of the brain (**Fig. 5e - g**).

**Figure 5.**
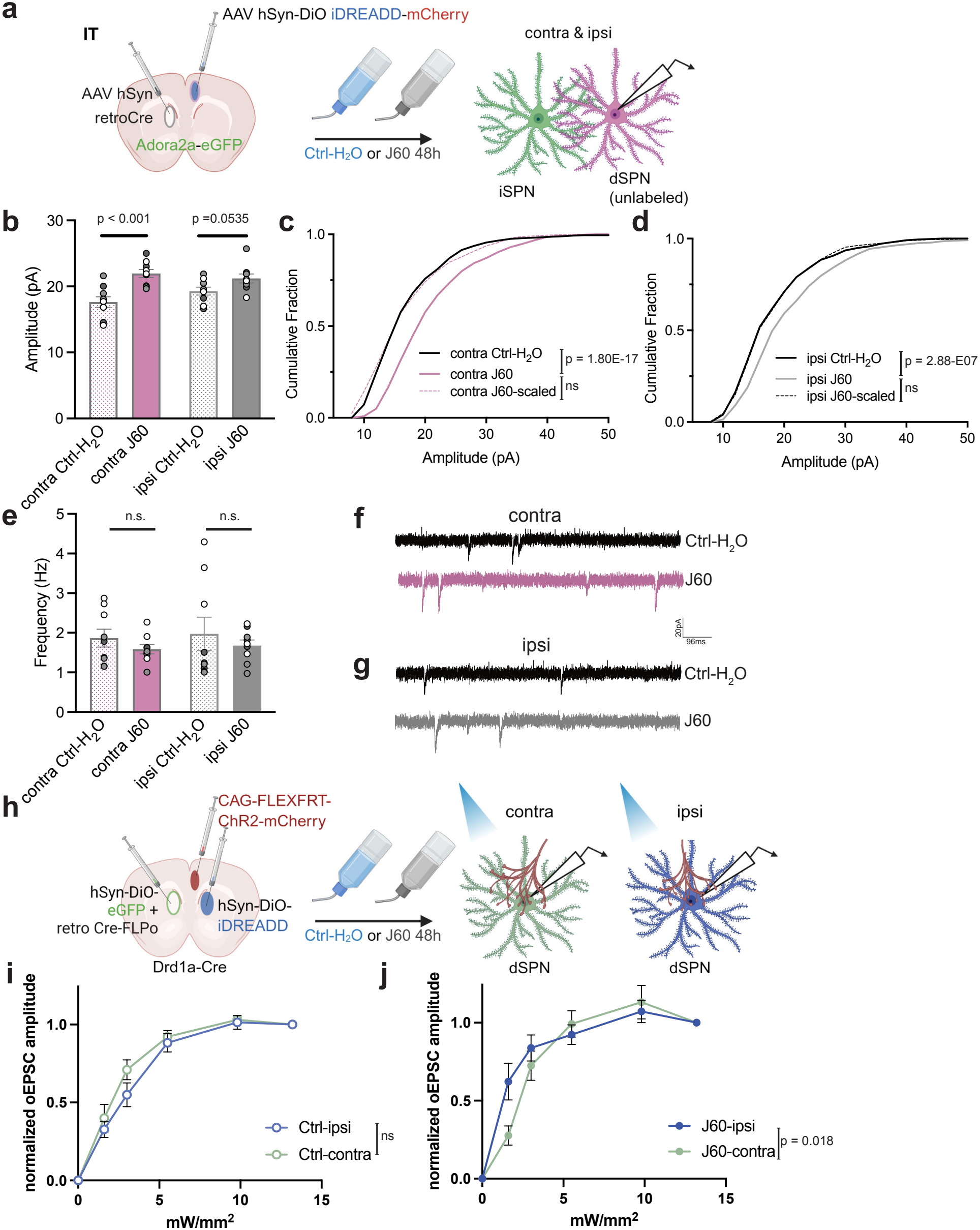
IT-cortical cells drive scaling in dSPNs. **a**, Schematic outlines an intersectional approach in which AAV retro-Cre was injected into the left DMS, and AAV Cre-dependent iDREADD in contralateral (right) PL of TgAdora2a-eGFP mice. mEPSCs were recorded from GFP-negative dSPNs on both sides of the brain after 48h of J60 or Ctrl-H_2_O. **b**, Bar graph/scatterplot of mean mEPSC amplitudes at dSPNs contralateral and ipsilateral to the cortical site of manipulation (2-way RM ANOVA, Suppl. Table 2, main effect of treatment, p values, Fisher’s post hoc test). Analysis of cumulative distribution plots **c, d**, of amplitudes shows significant, multiplicative upscaling in both contralateral and ipsilateral dSPNs (K-S tests, Suppl. Table 1). **e**, No significant differences observed in mEPSC frequency across all treatment groups (2-way RM ANOVA, Suppl. Table 2). Representative current traces from contralateral SPNs (**f**) and ipsilateral SPNs (**g**). **h**, Schematic outlines the approach in which AAV Cre-dependent iDREADD was injected into the DMS unilaterally, AAV Cre-dependent eGFP and AAV retro-Cre-dependent FLPo was injected in the contralateral DMS, and AAV FLEXFRT-dependent ChR2-mCherry in ipsilateral PL of Drd1a-Cre mice. **i**, Line graphs show optically evoked EPSC (oEPSC) amplitudes normalized to maximum at ipsilateral (blue) and contralateral (green) dSPN synapses measured at increasing light intensities after 48h of Ctrl-H_2_O or (**j**) J60 treatment (Mixed-effects model, Suppl. Table 2). In J60 treated mice, an interaction between stimulation intensity and hemispheres was detected (p = 0.022) but a multicomparison test shows significance only at the lowest stimulation intensity (**j**, Šidák’s test). **b** - **e,** n = 9 cells/ 3 mice/ treatment; **i** and **j**, n = 5 - 10 cells in 3 mice/per treatment.

These results show that sustained unilateral suppression of IT activity is sufficient to drive upscaling in dSPNs bilaterally. They also suggest that the strength of synapses generated by IT neurons will remain balanced across hemispheres following a unilateral dSPN perturbation. To test this, we took an intersectional approach to express FLP dependent-ChR2 in IT neurons, unilaterally in Drd1-Cre mice (right side), Cre-dependent-eGFP in contralateral dSPNs (left side), and -iDREADD in ipsilateral dSPNs (right side) (**Fig. 5h**, Suppl. Fig. 1g, h). J60 or control water was administered for 48h. In acute slices through DMS, IT terminals were stimulated with increasing light intensity, and the input-output relationship of optically evoked EPSCs (oEPSCs) was assessed in whole-cell recordings from dSPNs on both sides of the brain. Under control conditions evoked amplitudes (normalized to maximum) were similar in dSPNs across hemispheres as expected (**Fig. 5i**), and in response to 48h of unilateral dSPN suppression they differed only at the lowest stimulation intensity but were similar across hemispheres at all others (**Fig. 5j**). Collectively these data support that IT neurons have balanced outputs across hemispheres and work to equalize synaptic strength when activity in dorsomedial dSPNs perturbed unilaterally.

While dSPNs show an anatomical bias toward inputs from IT neurons ^47,48^, they also receive input from PT neurons. To assess the influence of PT neurons on dSPN adaptation, we injected AAVrg-Cre into the pontine nucleus and a Cre-dependent AAV-iDREADD into PL on the same side of the brain (right) in Drd1-tdTomato expressing mice (**Fig. 6a**, Suppl. Fig. 1f) and after three weeks, administered J60 or control water for 48h. Mean mEPSC amplitudes in dSPNs from J60-treated mice were not significantly different from control either ipsilateral or contralateral to the site of iDREADD expression (**Fig. 6b, c, d, f, g**). However, there was a significant increase in mean mEPSC frequency in ipsilateral but not contralateral dSPNs (**Fig. 6e, g**). This is consistent with the restriction of PL projections to a single hemisphere (e.g. **Fig. 3b**) and also suggests that changes in synapse number or synaptic vesicle release probability, rather than strength, are compensating for sustained suppression of PT neuron activity. They also imply that the decrease in mEPSC frequency observed when IT and PT ipsilateral cortical outputs are suppressed concurrent with dSPN suppression (**Extended Fig. 4a**) reflects the contribution of PT neurons.

**Figure 6.**
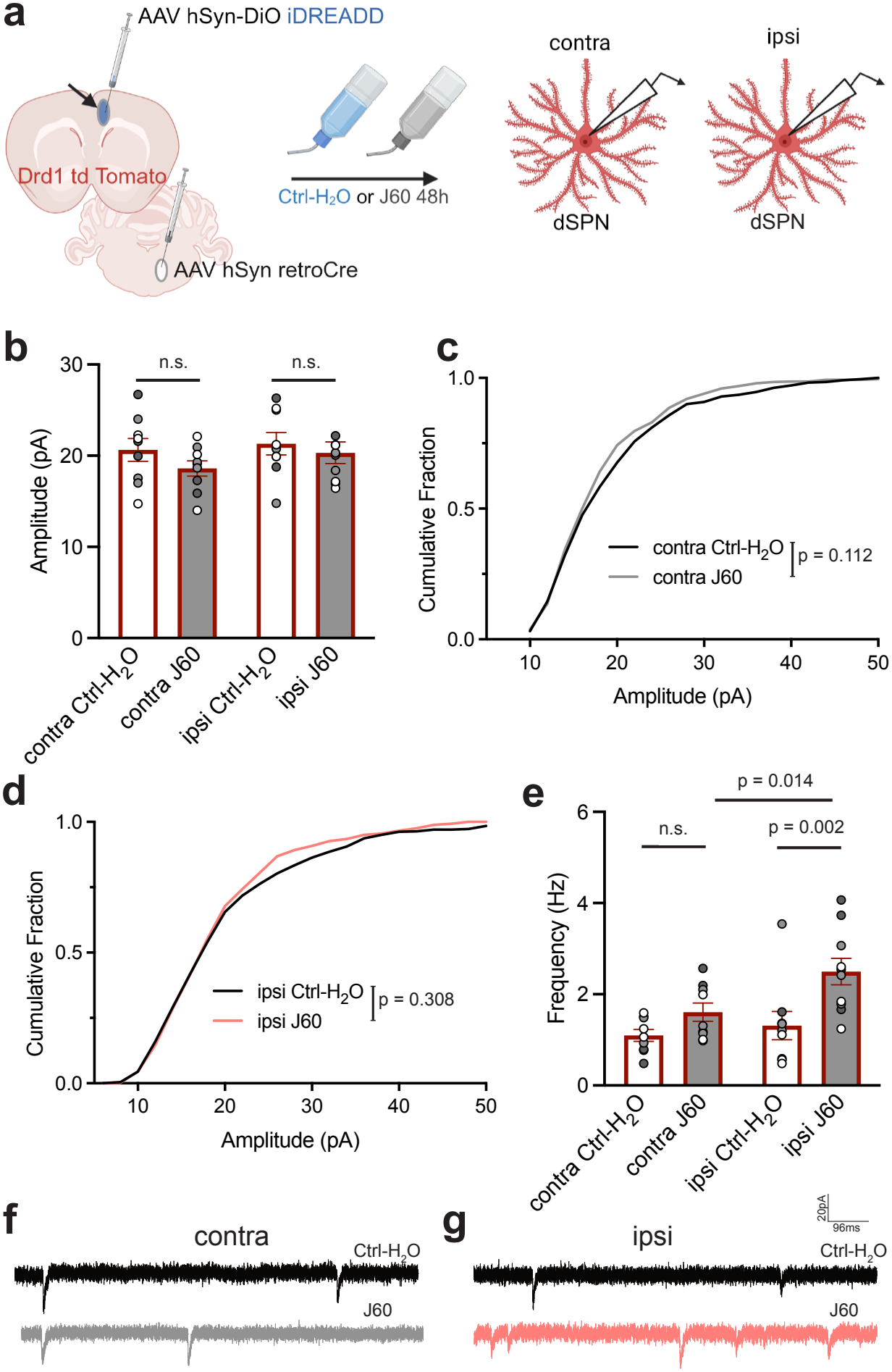
PT cortical cell suppression does not modulate synapse strength. **a**, Schematic outlines the approach in which AAV retro-Cre was injected in the pontine nuclei unilaterally, and AAV Cre-dependent iDREADD in ipsilateral PL of Drd1a-tdTomato mice. mEPSCs were recorded from tdTomato-labeled dSPNs contralateral and ipsilateral to the PL injection after 48h of J60 or control water. **b**, Mean mEPSC amplitudes and **c, d**, cumulative distribution plots of amplitudes show no significant differences (2-way ANOVA, Suppl. Table 2; K-S tests, Suppl. Table 1). **e**, Significant increase in mEPSC frequency was observed in J60-treated ipsi-dSPNs compared to control and to contralateral dSPNs (2-way ANOVA, Suppl. Table 2, Fisher’s post hoc test). **f, g**, Representative current traces from contralateral (**f**) and ipsilateral (**g**) dSPNs. Top trace, Ctrl-H_2_O; bottom trace, J60. n = 9 - 10 cells/ 3 mice/ treatment.

### Bilateral manipulation reverses the direction of adaptation seen with unilateral manipulations

Collectively, the model suggests that cortical IT neurons serve as interhemispheric comparators of activity, triggering adaptive mechanisms to equalize striatal activity on both sides of the brain. Thus, when ipsilateral dSPN activity is suppressed, contralaterally projecting IT cortical neuron input drives downscaling in contralateral dSPNs to match activity levels on both sides. If this is the case, then a bilaterally matching manipulation of striatal activity up or down would be expected to modulate the direction of postsynaptic scaling in a conventional way, similar to the manipulations of IT neurons alone (**Fig. 5**). To test this, we expressed eDREADD bilaterally in dSPNs and administered J60 or control water for 48h (**Fig. 7a**). Consistent with the model, bilateral eDREADD activation downscaled dSPN amplitudes. There was a significant decrease in mean dSPN amplitude (**Fig. 7b**), and a significant, leftward, multiplicative shift in the cumulative distribution plot of J60 amplitudes compared to control (K-S tests, **Fig. 7c, e**, Suppl. Table 1). Conversely, when we expressed iDREADD bilaterally in dSPNs and administered J60 or water for 48h (**Fig. 7f**), dSPN amplitudes upscaled. There was a significant increase in mean mEPSC amplitude and a significant rightward, multiplicative shift in the cumulative distribution plot of amplitudes in suppressed neurons compared to control (K-S tests, **Fig. 7g, h, j**, Suppl. Table 1). Thus, when activity is manipulated in a manner that is balanced across hemispheres, dSPN synaptic strength adapts in a way that is consistent with homeostatic stabilization across the circuit. Bilateral dSPN activation also significantly decreased mean mEPSC frequency (**Fig. 7d**), but bilateral dSPN suppression had no effect on this metric (**Fig. 7i**).

**Figure. 7.**
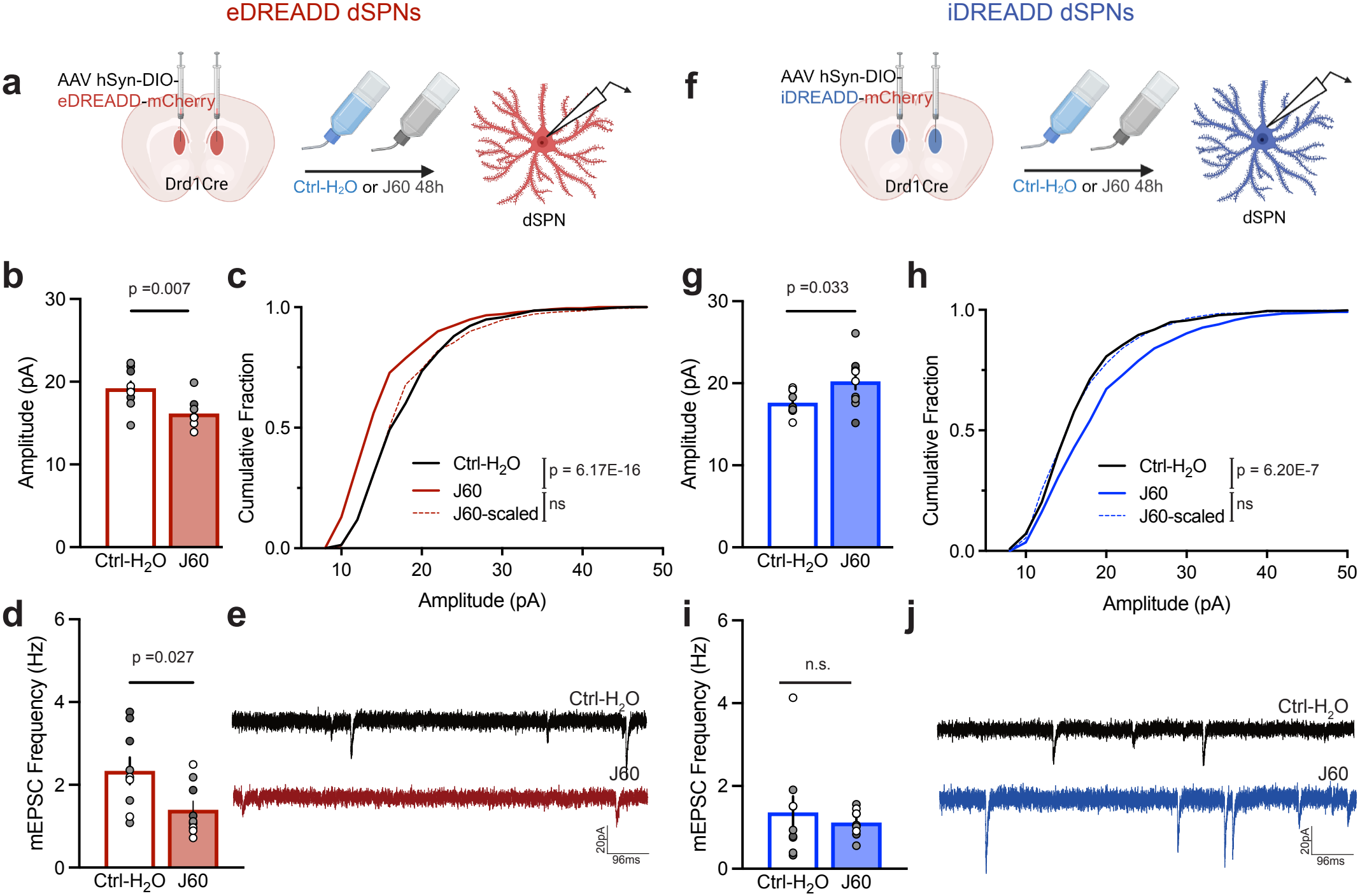
Bilateral manipulation reverses direction of dSPN adaptation. **a** and **f**, Schematics outline strategy used for bilateral activation (**a,** red) or suppression (**f,** blue) of dSPNs. **b**, Bar graph of mean mEPSC amplitude of J60-treated eDREADD expressing dSPNs compared to eDREADD expressing controls (Unpaired t-test). **c**, Cumulative distribution plots of mEPSC amplitude show a leftward shift that is significant (K-S test) for J60 (solid red) vs. Ctrl-H_2_O (black); and multiplicative (dotted red vs. black, K-S test). **d**, Bar graph of mean mEPSC frequency (Unpaired t-test). **e**, Representative current traces from Ctrl-H_2_O (top) and J60-treated (bottom) mice. **g**, Bar graph of mean amplitude mEPSC of J60 activated iDREADD-expressing dSPNs compared to iDREADD expressing/water treated controls (Unpaired t-test). **h**, Cumulative distribution plot of mEPSC amplitudes (solid blue vs. black) shows a significant rightward shift in J60 group (K-S test); that scales multiplicative (dotted blue vs black; K-S test). **i**, Bilateral suppression produced no significant differences between groups in mEPSC frequency (Welch’s test, p = 0.558). **j**, Representative current traces from Ctrl-H_2_O (top) and J60-treated (bottom) mice. n = 9-12 cells/3 mice/treatment.

### dSPN downscaling is abolished in a Parkinson’s mouse model

Prior work has shown that mice expressing mutations in LRRK2 (*Lrrk2*^G2019S^) show impairments in goal directed learning^29^. Based on this we asked whether dSPNs in knockin *Lrrk2*^G2019S^ mice would scale mEPSC amplitudes up and down appropriately in response to DREADD-mediated manipulation. In *Lrrk2*^G2019S^;*Drd1a-Cre* mice, we expressed Cre-dependent eDREADD or iDREADD bilaterally after which we administered J60 or control water for 48h (**Fig. 8a, e**). In response to eDREADD-mediated activation, excitatory synapses failed to downscale. There were no significant differences in mean mEPSC amplitude or frequency and no significant shift in the distribution of amplitudes in a cumulative distribution plot in J60-treated mice compared to control (**Fig. 8b - d**). In contrast, bilateral iDREADD-mediated suppression in *Lrrk2*^G2019S^ mice yielded a significant increase in mean mEPSC amplitude and a significant rightward, multiplicative shift in the cumulative distribution plot relative to control (**Fig. 8f, g**), similar to what is observed in wildtype mice. There was no change in mEPSC frequency (**Fig. 8h**).

**Figure 8.**
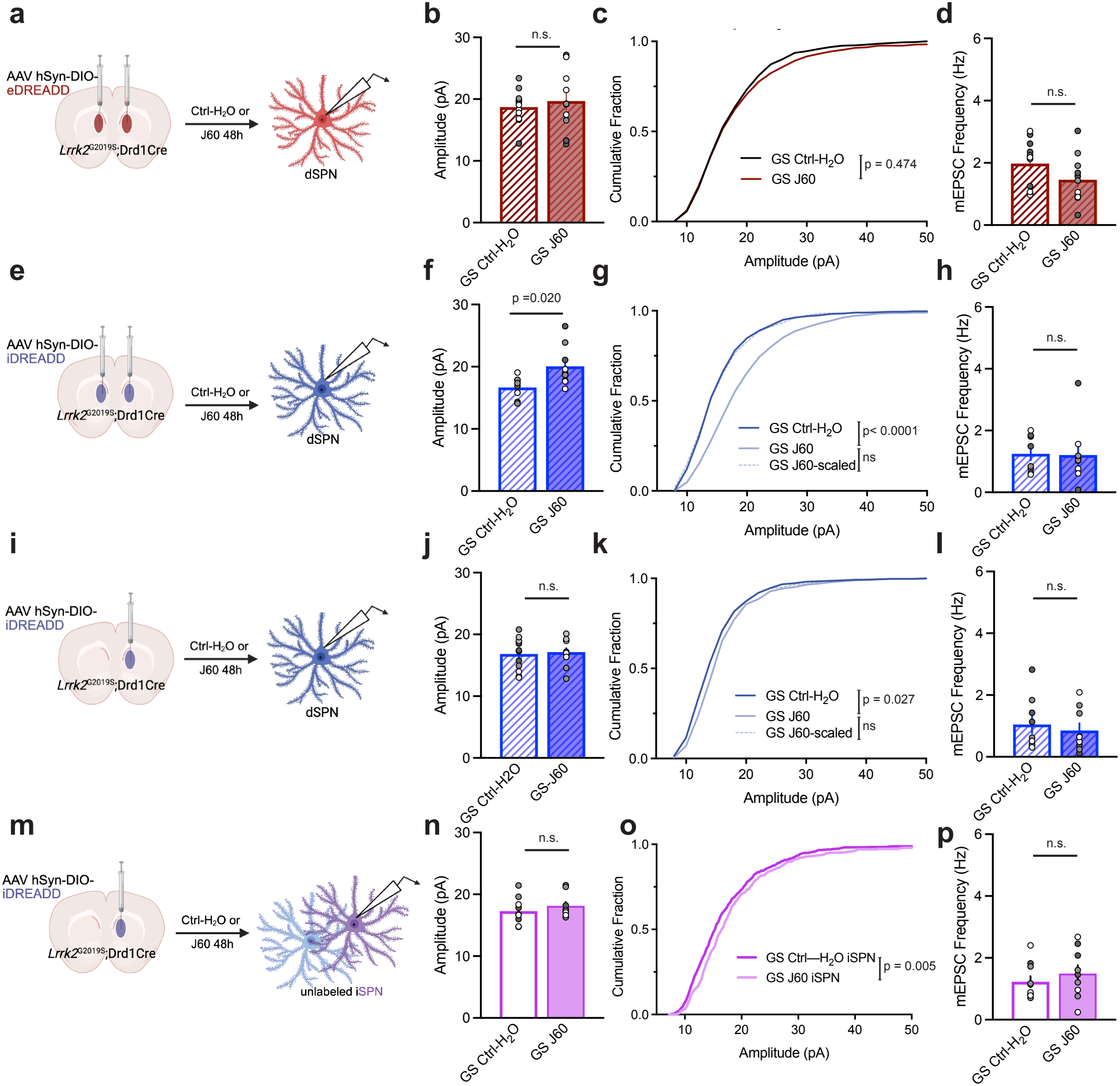
dSPNs in LRRK2^G2019S^ mice fail to scale down. **a, e, i, m,** Schematics outline experimental setups for the graphs shown to the right. **b, f, j**, Bar graphs/scatterplots show mean mEPSC amplitude in DREADD-expressing dSPNs recorded from GS mice given J60 (filled bar) or Ctrl-H_2_O (filled striped vs. white striped). (**b**, Unpaired t-test, p = 0.571; **j**, Unpaired t-test, p = 0.658). **c, g, k**, Cumulative distribution plots of mEPSC amplitudes, K-S test, Suppl. Table 1). **d, h, l**, Mean mEPSC frequency in DREADD-expressing dSPNs; no significant differences between groups (**d**, Unpaired t-test p = 0.127; **h**, Welch’s p = 0.923; **l**, Unpaired t-test p = 0.604; n = 9 - 12cells/3 mice per treatment). **n, o**, Bar graphs/scatterplots of mean mEPSC amplitude and frequency recorded in unlabeled iSPNs neighboring iDREADD-expressing dSPNs (**n,** Welch’s p = 0.370; **o**, Welch’s p = 0.423; n = 9=10 cells/3 mice/per treatment).

The data suggest that *Lrrk2*^G2019S^ dSPNs can upscale but fail to downscale. To confirm this, we tested whether unilateral iDREADD-mediated suppression in dSPNs would induce downscaling of mEPSC amplitudes in *Lrrk2*^G2019S^ dSPNs as it does in wildtype mice (**Fig. 8i**). Mean mEPSC amplitude was unchanged in J60-treated *Lrrk2*^G2019S^ dSPNs, and counter to what is observed in wildtype SPNs, there was a slight but significant shift in the J60-treated cumulative distribution plot of amplitudes to the right (**Fig. 8j, k**). Mean mEPSC frequency was unchanged (**Fig. 8l**). To examine the possibility that a compensatory response in iSPNs emerged in the context of the mutation, we recorded presumptive iSPNs (neighboring iDREADD-negative SPNs) in the same mice (**Fig. 8m**), but there were no differences in mean mEPSC amplitude or frequency (**Fig. 8n, p**). Here also, the cumulative distribution revealed a slight, but significant shift of the J60 curve to the right in *Lrrk2*^G2019S^ mice compared to control. Collectively, these findings indicate that dSPNs in *Lrrk2*^G2019S^ mice retain the capacity to upscale excitatory synaptic strength but are unable to downscale in response to a sustained change in activity.

## DISCUSSION

Here we show that prefrontal cortical IT neurons control excitatory postsynaptic adaptation in dSPNs in DMS in both hemispheres. dSPN synapses scale their synapse strength up or down multiplicatively in response to sustained activation or suppression, consistent with a cell wide response, but the chief driver is cortical input, and the direction of adaptation reflects the priority to normalize differences in activity levels between hemispheres. These network-based actions are not uniformly applied in all SPNs, but are channeled to dSPNs bilaterally, leaving synaptic strength in iSPNs largely unaffected. This indicates a level of functional specificity that extends beyond the bias predicted by anatomical connections between IT neurons and dSPNs ^47,48^, but is consistent with models of synapse plasticity that predict pathway-specific strengthening and weakening at corticostriatal synapses^49,50^. The obligation to balance activation states not only between dSPN and iSPN pathways but also across the two hemispheres, may contribute to the functional vulnerability of PFC -->DMS in developmental and age-related disorders^16,51–54^. Consistent with this prediction, dSPNs in DMS failed to downscale in response to sustained manipulation in mice carrying a Parkinson’s mutation.

Either enhancing or suppressing dSPN activity scales synaptic strength multiplicatively in dSPNs, but not iSPNs, through a non-cell autonomous mechanism. Several lines of evidence support this. When activity in dSPNs was suppressed or elevated unilaterally, changes in excitatory postsynaptic strength paradoxically amplified rather than countered the manipulation, switched direction when manipulations were bilateral, and could be blocked altogether by suppressing cortical activity in prefrontal cortex contralateral to the site of manipulated dSPNs. The data are also consistent with prior research showing that unilateral 6-OHDA lesions, which removes facilitatory input to dSPNs, diminishes corticostriatal synaptic strength in dSPNs ^55–57^. Cortical control over SPN plasticity is probably fundamental to this circuit. During the first two postnatal weeks in mice, sustained bilateral silencing or chemogenetic suppression of dSPN activity decreases synapse formation through a network-based mechanism that lies downstream of diminished cortical activity and is mediated equally across dSPNs and iSPNs^38^. However, this early impact of cortical activity on synaptogenesis is transient, ending by the second postnatal week^58–61^.

Our findings indicate that contralaterally projecting corticostriatal IT neurons are both necessary and sufficient to promote postsynaptic up or downscaling in dSPNs (i.e. **Figs. 4, 6**). Suppressing activity selectively in IT neurons for 48h is sufficient to induce postsynaptic upscaling in dSPNs on both sides of the brain, and the dSPN downscaling that is normally observed in response to their unilateral suppression is prevented by concurrent suppression of contralateral, but not ipsilateral, PFC excitatory activity. These data support a model in which cortical IT neurons projecting to both striata serve as cross-hemispheric comparators of dSPN activity, and act to correct imbalances between hemispheres. In the case of unilateral dSPN manipulation, these IT neurons act to bring the unmanipulated side in register with the manipulated side, but when activity is manipulated similarly and concurrently in mirrored populations of dSPNs, there is no conflict between hemispheres and dSPN synaptic strength is modified to counter the manipulation according to conventional rules of homeostatic scaling. Consistent with this, following unilateral dSPN suppression, differences in synaptic strength between ipsilateral and contralateral projections were minimal (i.e. **Fig. 7j**).

Additionally, in frontal cortex, most corticostriatal IT neurons furnish projections to homotypic regions on both sides of the brain in cortex and in striatum, generating a contralateral map that is predictable across animals^26,28^, which we confirmed (i.e. **Fig. 3**). This symmetry declines caudally in motor and somatosensory regions in a manner that is consistent with differing regional responsibilities; frontal areas encoding decision making and reward prediction error require a unified outcome across hemispheres, while motor cortex engaged in a reach task requires lateralized actions. Consistent with this organization, activation of PFC IT projections to dSPNs is required for goal directed learning^1,62^. Theta stimulation of contralateral (presumably IT) cortical projections to SPNs produce synaptic potentiation, while similar activation of ipsilateral projections (IT + PT), depress SPN synapses^63^. While this study did not differentiate between dSPN and iSPNs, computational models predict that repetitive stimulation would strengthen synapses between IT neurons and dSPNs while weakening those between IT neurons and iSPNs^49,64^. IT neurons also have a higher rank in the local, cortical hierarchy in that they can send projections to PT neurons, but the reverse is rare^65^. This hierarchy could be seen in our data. Changes in mEPSC frequency emerged only when activity in PT neurons alone or in both IT and PT neurons was suppressed (i.e. **Ext. Fig. 4a**, **Fig. 6e**). The effect of PT neuron activity on dSPN frequency and not amplitude, also suggests that PT--> dSPNs synapses may favor adaptation via changes in synapse number or release probability rather than strength.

dSPNs in mice carrying mutant LRRK2 (G2019S) failed to downscale EPSC amplitudes in response to either unilateral suppression or bilateral stimulation, yet upscaling remained similar to wildtype mice. This indicates that adaptive plasticity in this circuit, which is required for goal-directed learning^66,66^, has narrowed, a finding that is consistent with impairment in goal-directed learning that these mice display^29^. Lack of downscaling is also consistent with prior work showing that AMPAR subunit internalization is impaired in dSPNs in *Lrrk2*^G2019S^ mice^9^. More generally, these findings highlight the fundamental role played by IT neurons in balancing circuit activity levels between hemispheres. Deficits in executive function are prominent in multiple different human disease conditions, and this may be due in part to the prioritization applied to circuit stabilization. Asymmetric perturbations in corticostriatal drive that occur in unilateral injury, unilateral pharmacological treatment, or the unilateral onset of dopaminergic pathology in early Parkinson’s^67^ would be predicted to engage scaling mechanisms that exacerbate rather than counter sustained changes in activity.

Collectively, these data have uncovered a strategy and prioritization scheme deployed by bilateral IT neuron connectivity with dSPNs to homeostatically balance activity within and across hemispheres. Further we find that this strategy is unidirectionally disrupted in mice carrying a Parkinson’s mutation when dopaminergic innervation is intact. These data serve as a baseline for understanding functional mechanisms supporting bilaterally coordinated behaviors.

## Online Methods

### Mice

Adult (p60-90) male and female Drd1a-Cre mice (B6;129-Tg(Drd1-cre)120Mxu/Mmjax; the Jackson Laboratory^68^), Drd1a-tdTomato mice (B6.Cg-Tg(Drd1a-tdTomato)6Calak/J; strain 016204^31^; gift from the Eric Nestler laboratory), Adora2a-GFP mice (Tg(Adora2a-EGFP)EP141Gsat^46^; gift from the Eric Nestler laboratory) were used as specified in individual experiments. Adult C57BL/6NTac mice were used for assessing anxiety. To measure the impact of Parkinson’s disease linked genetic mutation *Lrrk2*^G2019S^ on synaptic adaptation, we used adult, male and female heterozygous knockin *Lrrk2*^G2019S^ mice (C57BL/6-*Lrrk^2tm4.1Arte^* (Taconic)^40^) and *Lrrk2*^G2019S^;Drd1a-Cre mice. Genotyping was performed by Transnetyx (Cordova, TN). Mice were weaned at postnatal day 21 (P21), after which they were maintained in same-sex groups of 3–5 animals per cage under standard laboratory conditions. All animal procedures were conducted in strict accordance with the guidelines of the Institutional Animal Care and Use Committee (IACUC) of the Icahn School of Medicine at Mount Sinai and those of the National Institutes of Health.

### Stereotaxic Surgery and Chemogenetics

Stereotaxic surgeries were performed on mice between postnatal days (P) 30 - 40 unless specified otherwise in the results. Anesthesia was induced with 5% isoflurane vaporized in oxygen (1 - 1.5 L/min) and maintained at 1 - 1.5% during the procedure. Mice were secured in a stereotaxic frame (David Kopf Instruments), and viral injections (300 nL per site unless co-injecting two viruses (200 nL/virus)) were delivered unilaterally or bilaterally as specified for each experiment using a Nanoject III injector (Drummond Scientific Instruments) at a rate of 1 nL/s. Following infusion, the needle was left in place for 10 min to allow diffusion and was withdrawn slowly to prevent backflow. Postoperative analgesia was provided with buprenorphine (0.1 mg/kg, subcutaneous). Mice were returned to their home cages and allowed to recover for 3 weeks before electrophysiological recordings. The following viral constructs (all from Addgene) were used: Cre-dependent activating DREADD (AAV1-hSyn-DIO-hM3D(Gq)-mCherry, cat. No. 44361), Cre-dependent inhibitory DREADD (AAV1-hSyn-DIO-hM4D(Gi)-mCherry, cat. No. 44362), activating DREADD (AAV1-CaMKIIa-hM3D(Gq)-mCherry, cat. No. 50476), inhibitory DREADD (AAV1-CaMKIIa-hM4D(Gi)-mCherry, cat. No. 50457), retro-Cre (pENN.AAVrg.hSyn.Cre.WPRE.hGH, cat. No. 105553), Cre-dependent GFP (AAV1-hSyn-DIO-EGFP, cat. No. 50457), retrograde rAAV-syn-Flpo (cat. No 174378-AAVrg, and Flp-dependent excitatory opsin AAV1-CAG-FLEXFRT-ChR2(H134R)-mcherry (Cat. No. 75470-AAV1) and from the Stanford Vector core AAV1 hSyn FLEx mGFP-2A-Synaptophysin-mRuby. Stereotaxic coordinates (in mm relative to bregma): dorsomedial striatum (DMS; AP +1.0, ML ± 1.5, DV – 2.8), prefrontal cortex (PFC; AP +1.9, ML ± 0.3, DV – 2.2), and pontine nucleus (PN; AP – 4.00, ML ± 0.75, DV – 4.5). Injection sites and expression were verified using an epifluorescence microscope in slices generated for live recording experiments and examples were imaged post hoc using an epifluorescence stereoscope (Olympus MVX10) or microscope (Leica DMi8) (Suppl. Fig. 1). For DREADD activation, JHU37160 (J60^32^) was administered via drinking water. J60 was dissolved in tap water at a concentration of 0.1 mg/mL with 10 mM saccharin chloride added to improve palatability. 10mM saccharin choloride-water was administered as a control unless otherwise specified. Mice received J60-containing or control water for 48 h unless otherwise indicated.

### Elevated Plus Maze

The elevated plus maze comprised four arms (35 x 6 cm each) in a “+” formation, with two open arms across from each other and perpendicular to two closed arms, and a center square (6 x 6 cm) in the middle of the apparatus. The open arms had a 0.5 cm wall to prevent falling off, while the closed arms had a 20 cm wall to enclose the sides of the arm. The elevated platform sat 74 cm above the floor and 112 cm below a mounted Logitech 1080p HD camera. ANY-maze (Stoelting Co. v7.6) was used to track movement during the task and analyze outcomes. Each mouse was habituated to the corridor outside of the testing rooms for 1 h, and the maze was wiped down with 70% ethanol and given 5 mins to dry before each session. Mice were placed in the entrance of an open arm facing into the center platform and allowed to move freely throughout the maze for 10 mins under uniform overhead white light. We documented percentage of time spent in open and closed arms, number of entries to each arm, and we generated an anxiety index (% time open arms/# open arm entries). Data were compared using a two-tailed t-test. No mice or data points were excluded.

### Immunohistochemistry

Mice expressing either activating or inhibiting DREADDs were injected with either J60 (0.1mg/kg) or saline, intraperitoneally. Ninety mins following injection, mice were perfused transcardially with 4% paraformaldehyde (PFA) in phosphate-buffered saline (PBS; pH 7.3). Brains were post-fixed in 4% PFA for 6h at 4°C, then coronally sectioned at 50 μm using a Leica VT1000S vibratome. Free-floating sections were processed for immunocytochemical localization of c-Fos. Sections were blocked in 2% bovine serum albumin (BSA) with 0.3% Tween-20 in TBS for 1 h at room temperature, followed by incubation for 72 h at 4°C in primary antibody solution containing guinea pig anti–c-Fos (1:500, Synaptic Systems, cat. no. 226 308, RRID: AB_2905595). After six ten-minute TBS washes, sections were incubated for 1 h in Alexa Fluor–conjugated secondary antibody diluted in 2% BSA with 0.3% Tween-20 in TBS (anti–guinea pig Alexa 647, 1:500, Jackson ImmunoResearch, cat. no. 106-605-003, RRID: AB_2337446), followed by nuclear counterstaining with 0.005% DAPI in PBS for 20 min. Sections were mounted onto slides and coverslipped with Mowiol mounting medium.

### Microscopy

All imaging was carried out at the Microscopy and Advanced Bioimaging CoRE of the Icahn School of Medicine at Mount Sinai. Immunolabeling was imaged with an Andor Dragonfly 620 configured as a spinning disk confocal imager with a 25-micron pinhole disk rotating at 6000RPM. It was equipped with a PlanApo 10x objective lens, NA 0.45. Lasers were sent through the Borealis illumination system to ensure uniform illumination and no background correction was performed. Images were captured with the Andor iXon EMCCD / Sona sCMOS camera. The following imaging channels were established all at a pinhole size of 40: 405nm laser, emission 442nm, camera exposure of 20 ms; 561nm laser, emission 634nm, camera exposure of 10ms and 640nm laser, emission 725nm. Resolution was set at 0.603nm X 0.603nm X 0.911nm, 10 optical slices through cFos labeling were captured. and tiled images were stored in the native IMS (Imaris) format for stitching. Using FIJI, maximum intensity z-projections were generated to estimate DREADD labeled cells expressing c-Fos. mCherry labeling was used to generate an ROI within which mCherry labeling and cFos labeling were segmented using a threshold. Analyze particles was used to estimate and mask labeled neurons and mask images were multiplied to identify and count neurons expressing both markers.

### Electrophysiology

Whole-cell patch clamp recordings were performed in acute striatal slices as described previously^9,69,70^. Following recovery, slices were transferred to a recording chamber maintained at 31°C and continuously perfused with ACSF ((in mM): 117 NaCl, 4.7 KCl, 1.2 MgSO_4_, 2.5 CaCl_2_, 1.2 NaH_2_PO_4_, 24.9 NaHCO_3_, and 11.5 glucose) containing Gabazine (GBZ; 10 µM), Tetrodotoxin (TTX; 0.1 µM), and AP5 (50 µM) to pharmacologically isolate miniature excitatory, AMPAR-mediated postsynaptic currents (mEPSCs). Patch electrodes were pulled from borosilicate glass capillaries (resistance 2–4 MΩ) and filled with an internal solution containing (in mM): 124 K-gluconate, 10 HEPES, 10 phosphocreatine di(Tris), 0.2 EGTA, 4 Mg-ATP, and 0.3 Na-GTP (pH 7.3, 290–295 mOsm). In DMS, dSPNs were identified based on fluorescence or genetic labeling, as specified for each experiment and visualized using an upright epifluorescence microscope (BX50WI, Olympus) equipped with a 40× water-immersion objective and an IR-1000 infrared CCD monochrome video camera (DAGE-MTI). Whole-cell recordings were obtained in voltage-clamp mode, and data were acquired using Clampfit software (Molecular Devices). mEPSC data were low-pass filtered at 5 kHz and analyzed using Mini Analysis software (Synaptosoft). Detection thresholds were set at 5 pA for amplitude and 15 pA·ms for area. For each cell, the cumulative probability distribution of mEPSC amplitudes was generated using the first 50 detected events under each experimental condition. To activate channelrhodopsin [ChR2(H134R)]-expressing IT terminals surrounding dorsomedial dSPNs, we used objective-coupled LEDs (473 nm, 20 mW/mm²; Prizmatix) driven by transistor–transistor logic (TTL) pulses. Starting from the minimal intensity needed to evoke a glutamatergic response at resting membrane potential, light intensity was increased in five steps (1.6, 3.0, 5.5, 9.8, and 13.2 mW/mm²) to construct input-output curves, with stimulus power confirmed at each step using an optical power meter (Thorlabs). Because terminal density and light penetration varies across cells, optically-evoked EPSC (oEPSC) amplitudes at each intensity were normalized to that cell’s own maximal response^71^. Intrinsic excitability was assessed in whole-cell current-clamp recordings from dSPNs expressing either eDREADD or iDREADD, identified by fluorescent reporter expression. Action potentials were evoked by a series of depolarizing current steps (500 ms duration, 20 pA increments, delivered at 10 s interpulse intervals). To assess the effectivenss of J60 treatment, at baseline, we quantified the number of action potentials fired at each current step, rheobase (the minimum current required to evoke the first action potential), and resting membrane potential. The same protocol was then repeated following bath application of J60 (5 µM, 10 min wash-in), with all measures taken from the same cell before and after drug application. Identical recordings were performed in DREADD-negative dSPNs to control for off-target effects of J60 (10 µM, 10 min wash-in).

### Bilateral Symmetry Analysis

Single neuron reconstructions from mouse PL were accessed from the Janelia Mouselight project^45^ as JSON files. Coordinates were in the Allen mouse brain CCFv2.5. Corticostriatal neurons were selected based on presence of a cell body in PL and presence of terminals in dorsal striatum. PT (and corticothalamic) neurons were excluded from analysis based on their trajectory outside the telencephalon. The midline was set at x = 5,700 µm and an axon was ipsilateral if it fell on the same side and contralateral, otherwise. Axon lengths were summed separately for the ipsilateral and contralateral hemispheres and reported in mm. Spatial symmetry of ipsilateral and contralateral arbors was quantified using a Jaccard index as described^45^. Contralateral arbors were mirrored onto the ipsilateral side by indexing the mediolateral axis by distance from the midline, |x − 5,700 µm|, and axon lengths within each target were binned into 1 mm cubic voxels making mirror-image locations fall in the same voxel. With I and C as the sets of voxels occupied by ipsilateral and contralateral axons: J = |ipsi voxel set ∩ contra voxel set|/ |ipsi voxel set ∪ contra voxel set|. J ranges from 0 (no mirrored voxels) to 1 (identical voxel occupancy). A voxel counted if it held one or more segments, no matter the length. Claude Opus 5.5. (Anthropic, 2026) was used to generate the python script and analyses were run in Python.

### Data Analysis and Statistics

Statistical comparison of two groups was conducted using two-tailed Student’s t tests, or when data were not normally distributed (Shapiro-Wilk) or variances were unequal (F-test), using Welch’s t-test. For comparison of more than two groups, Bartlett’s test for equal variance was performed; subsequent one-way ANOVAs were conducted to compare across groups with equal variances. To compare data having two independent variables (i.e. treatment and brain hemisphere), two-way ANOVA was performed. A p value ≤ 0.05 was considered significant. Data are presented as mean values ± SEM. Numbers, posttests used, and nonsignificant p values are given in the figure legends. Significant p values are provided in the relevant panels and ANOVA details are provided in Suppl. Table 2. To test whether shifts in amplitude could be called multiplicative scaling, we compared cumulative distribution frequency (CDF) plots using two different strategies. We first tested whether the amplitude shift was significant using a K-S test. For the conventional, most widely used, strategy developed by Turrigiano and colleagues^11,72^, amplitudes from control and J60-treated treated groups were then ranked in ascending order and paired by rank position. To accommodate unequal event counts the larger group was interpolated onto the rank positions of the smaller. A line y = ax + b was fitted to data by ordinary least squares (Suppl. Fig. 2, Suppl. Table 1). Treated amplitudes were rescaled by the inverse, and the rescaled distribution compared to control by K-S test (to test whether the transformation accounts for the shift). For the second strategy, the scaling factor was estimated independently by the iterative method developed by Kim, Tsien and Alger^37^ (KTA). Treated amplitudes were divided by a candidate factor, rescaled values falling below 6.6 pA were discarded (below threshold, which removed 0.01% of detected events), and the factor giving the highest K-S p value against control was retained (Suppl. Table 1). CDF analyses were performed in Python using NumPy, SciPy and pandas in an environment generated by Google Colab; K-S tests used scipy.stats.ks_2samp and linear fits numpy.linalg.lstsq. Claude Opus 5.5. (Anthropic, 2026) was used to write the python script to run the same datasets from all experiments through both conventional and KTA pipelines and to package the script into a jupyter notebook. AI was not used to make any changes to raw data files. Outputs were confirmed independently.

## Acknowledgements

This work was supported by R01NS135728 and R21NS130841 from the National Institute of Neurological Disorders and Stroke (GWH, DLB), the Rainwater Charitable Foundation’s 30th Anniversary Tau Leadership Fellowship (SG), and F31NS143362 from the National Institute of Mental Health (AT). Microscopy was performed at the Microscopy and Advanced Bioimaging CoRE at Mount Sinai, and the authors would like to thank Nikos Tzavaras and Arun Narasimhan for their initiative and guidance in image analysis. The authors would also like to acknowledge Sasha Turner, Matthew Fields, and Pamela Del Valle for technical assistance, and Clementine Blaschke and Eric Nestler for providing Drd1a-tdtomato and Adora2a-egfp mice. Schematics in figures created in https://BioRender.com. Graphical abstract created by Jill Gregory.

## Author Contributions

SG, GWH and DLB conceived the study, analyzed data and wrote the paper. SG performed immunolabeling, microscopy, surgeries and electrophysiology. AT and CAG performed and analyzed electrophysiology experiments. NW carried out behavioral assessments.

