## Supplemental Table 1 for "Prefrontal IT neurons drive cross-hemispheric postsynaptic scaling in dorsomedial striatum"

### SUPPLEMENTARY TABLE 1. LINES AND FACTORS

| Figure | CT_a | CT_b | KTA_k | KS_p_before | CT_KS_p_after | KTA_KS_p_after |
| --- | --- | --- | --- | --- | --- | --- |
| 2c | 1.40 | -3.05 | 1.17 | 1.97E-10 | 0.0596 | 0.3725 |
| 2i | 0.70 | 2.02 | 0.83 | 1.22E-07 | 0.1547 | 0.5617 |
| 3h | 0.67 | 1.80 | 0.78 | 5.48E-29 | 0.0954 | 0.0571 |
| 4c | 0.64 | 2.50 | 0.79 | 2.13E-25 | 0.4135 | 0.0241 |
| 4d | 1.36 | -6.45 | 1.01 | 0.8179 | 0.0019 | 0.9643 |
| 4h | 1.14 | -2.09 | 1.02 | 0.5997 | 0.4914 | 0.9390 |
| 4i | 0.61 | 3.37 | 0.78 | 1.08E-16 | 0.4408 | 0.3931 |
| 5c | 1.06 | 2.83 | 1.238 | 1.80E-17 | 0.0808 | 0.9816 |
| 5d | 1.21 | -1.25 | 1.13 | 2.88E-07 | 0.7664 | 0.9390 |
| 6c | 0.94 | 0.34 | 0.97 | 0.1123 | 0.2702 | 0.4914 |
| 6d | 0.79 | 3.39 | 0.975 | 0.3077 | 0.3487 | 0.5446 |
| 7c | 0.86 | -0.27 | 0.82 | 6.17E-16 | 0.0681 | 0.5446 |
| 7h | 1.30 | -2.75 | 1.10 | 6.20E-07 | 0.3494 | 0.1344 |
| 8c | 1.29 | -4.45 | 1.01 | 0.4745 | 0.1448 | 0.5218 |
| 8g | 1.30 | -1.28 | 1.20 | 1.30E-15 | 0.5218 | 0.4294 |
| 8k | 1.09 | -0.4 | 1.06 | 0.0268 | 0.9101 | 0.9963 |
| 8o | 1.41 | -5.39 | 1.08 | 0.0049 | 0.0005 | 0.9230 |
| T | 1.85 | -8.65 | 1.16 | 2.21E-23 | 0.0039 | 1.59E-06 |

Kim/Tsien/Alger Test (KTA):scaling factor = k; theta < 6.6pA
