## Supplemental Table 2 for "Prefrontal IT neurons drive cross-hemispheric postsynaptic scaling in dorsomedial striatum"

### SUPPLEMENTARY TABLE 2. ANOVA TABLES

| figure 1d | **Effect** | **F** | **df** | **p** |
|---|---|---|---|---|
| | Current step | 5.055 | 1.887, 18.87 | 0.0188 |
| | Current step | 22.09 | 1.887, 18.87 | < 0.0001 |
| | J60 treatmen | 9.114 | 1, 10 | 0.0129 |

| figure 1h | **Effect** | **F** | **df** | **p** |
|---|---|---|---|---|
| | Current step | 4.34 | 1.585, 19.01 | 0.0354 |
| | Current step | 41.48 | 1.585, 19.01 | < 0.0001 |
| | J60 treatmen | 6.24 | 1, 12 | 0.028 |

| figure 1l | **Effect** | **F** | **df** | **p** |
|---|---|---|---|---|
| | Current × Ge | 1.198 | 3.787, 30.29 | 0.3312 |
| | Current | 9.471 | 1.262, 30.29 | 0.0025 |
| | Genotype-tre | 1.461 | 3, 24 | 0.25 |

Two-way mixed design ANOVA, df for current and interaction are Geisser-Greenhous corrected.

| figure 4b | **Effect** | **F** | **df** | **p** |
|---|---|---|---|---|
| | DREADD × He | 8.996 | 1, 34 | 0.005 |
| | DREADD | 15.66 | 1, 34 | 0.0004 |
| | Hemisphere | 4.499 | 1, 34 | 0.0413 |

| figure 4g | **Effect** | **F** | **df** | **p** |
|---|---|---|---|---|
| | DREADD × He | 11.47 | 1, 33 | 0.0018 |
| | DREADD | 10.11 | 1, 33 | 0.0032 |
| | Hemisphere | 0.6471 | 1, 33 | 0.4269 |

Ordinary two-way ANOVA

| ext fig 4a | **Effect** | **F** | **df** | **p** |
|---|---|---|---|---|
| | DREADD × He | 6.555 | 1, 31 | 0.0156 |
| | DREADD | 3.239 | 1, 31 | 0.0817 |
| | Hemisphere | 0.0346 | 1, 31 | 0.8537 |

| ext fig 4b | **Effect** | **F** | **df** | **p** |
|---|---|---|---|---|
| | DREADD × He | 0.3553 | 1, 33 | 0.5552 |
| | DREADD | 2.042 | 1, 33 | 0.1624 |
| | Hemisphere | 0.3496 | 1, 33 | 0.5583 |

Ordinary two-way ANOVA

| figure 6b | **Effect** | **F** | **df** | **p** |
|---|---|---|---|---|
| | DREADD × He | 3.122 | 1, 32 | 0.0868 |
| | DREADD | 21.19 | 1, 32 | < 0.0001 |
| | Hemisphere | 0.4451 | 1, 32 | 0.5095 |

| figure 6e | **Effect** | **F** | **df** | **p** |
|---|---|---|---|---|
| | DREADD × He | 0.0007783 | 1, 32 | 0.9779 |
| | DREADD | 1.27 | 1, 32 | 0.2682 |
| | Hemisphere | 0.1593 | 1, 32 | 0.6925 |

Ordinary two-way ANOVA

| figure 6i | **Effect** | **F** | **df** | **p** |
|---|---|---|---|---|
| | Laser intensit | 3.175 | 1.164, 19.78 | 0.0852 |
| | Laser intensit | 24.47 | 1.164, 19.78 | < 0.0001 |
| | Hemisphere | 5.273 | 1, 17 | 0.0346 |

| figure 6j | **Effect** | **F** | **df** | **p** |
|---|---|---|---|---|
| | Laser intensit | 3.178 | 1.234, 18.50 | 0.0842 |
| | Laser intensit | 8.317 | 1.234, 18.50 | 0.0069 |
| | Hemisphere | 0.03016 | 1, 15 | 0.8644 |

Two-way mixed design ANOVA, df for stimulus intensity and interaction are Geisser-Greenhous corrected.

| figure 7b | **Effect** | **F** | **df** | **p** |
|---|---|---|---|---|
| | DREADD × He | 0.203 | 1, 33 | 0.6552 |
| | DREADD | 1.763 | 1, 33 | 0.1934 |
| | Hemisphere | 1.102 | 1, 33 | 0.3015 |

| figure 7e | **Effect** | **F** | **df** | **p** |
|---|---|---|---|---|
| | DREADD × He | 1.87 | 1, 33 | 0.1807 |
| | DREADD | 11.8 | 1, 33 | 0.0016 |
| | Hemisphere | 5.012 | 1, 33 | 0.032 |

Ordinary two-way ANOVA
