## Supplemental Figure 1 for "Prefrontal IT neurons drive cross-hemispheric postsynaptic scaling in dorsomedial striatum"

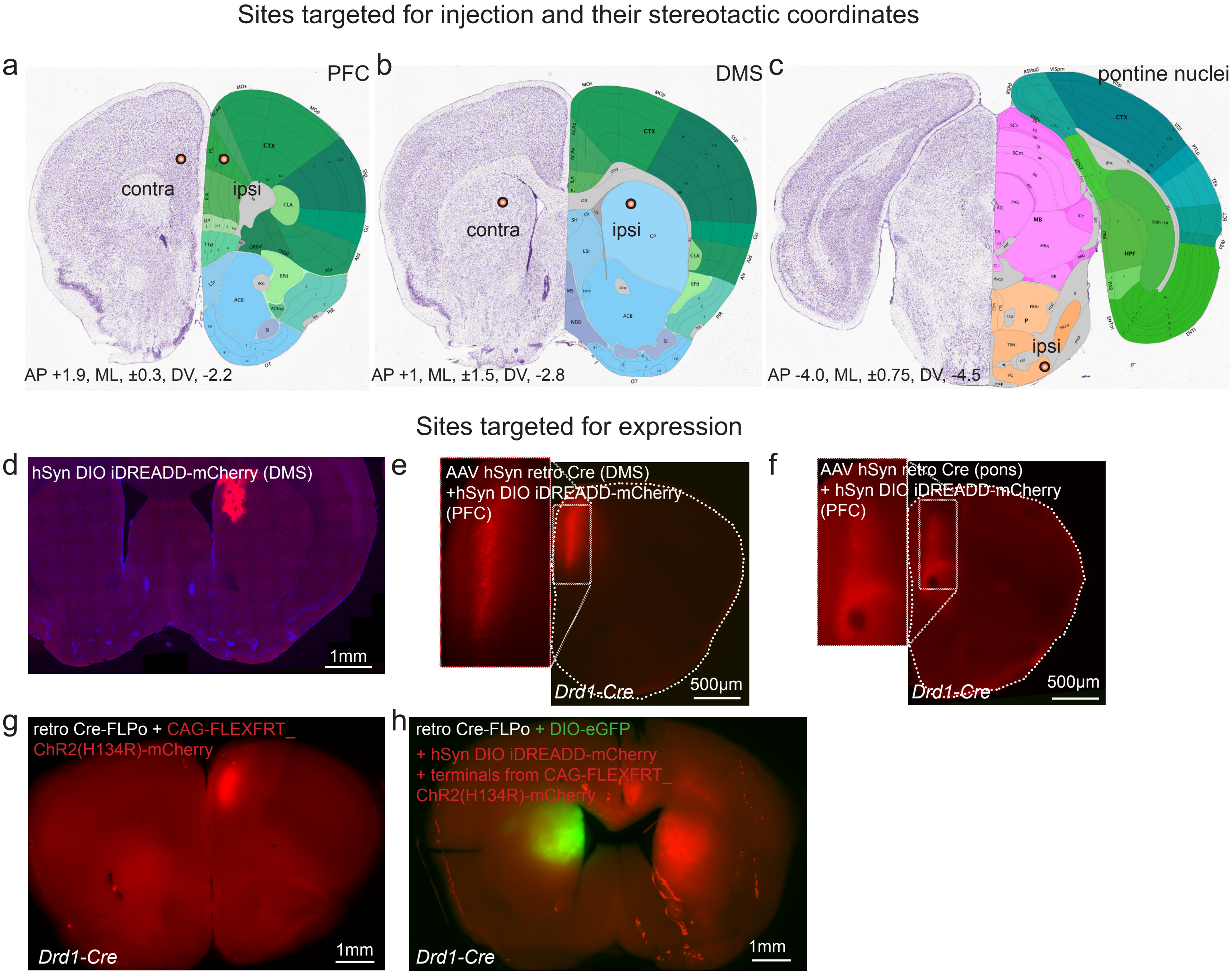


**Suppl. Figure 1.** *Sites targeted for injection and expression*. **a-c. Nissl (left) and atlas annotation (right)** from the Allen Mouse Brain Atlas and Allen Reference Atlas at the same position. Stereotactic coordinates used are noted at the bottom and approximate injection sites are indicated by dots. **d.** Widefield, stitched image of mCherry expression in Drd1-Cre mice injected in DMS (as in **b**) with DIO-eDREADD-mCherry ipsilaterally (red, DAPI label in blue). **e**. Stereoscope images of Cre-dependent iDREADD-mCherry expression in PL and IL following the introduction of AAV-retro-Cre in contralateral DMS (as in **b**). Inset shown at increased magnification. **f**. Stereoscope images of Cre-dependent iDREADD mCherry expression in PL and IL following the introduction of retro-Cre in ipsilateral pons (as in **c**). **g**. FLPo dependent expression of ChR2(H134R)-mCherry expression in PL after retro-Cre-Flpo introduction into contralateral DMS. **h**. At a site caudal to that shown in **g** from the same mouse, Cre-dependent eGFP expression in contralateral DMS at left (green), and ChR2(H134R)-mCherry labeled cloud of red in DMS on both sides of the brain. Labels on each image show viruses injected and magnification bars are at bottom right.
