## Supplemental Figure 2 for "Prefrontal IT neurons drive cross-hemispheric postsynaptic scaling in dorsomedial striatum"

### Suppl. Figure 2. Linear Regression Plots

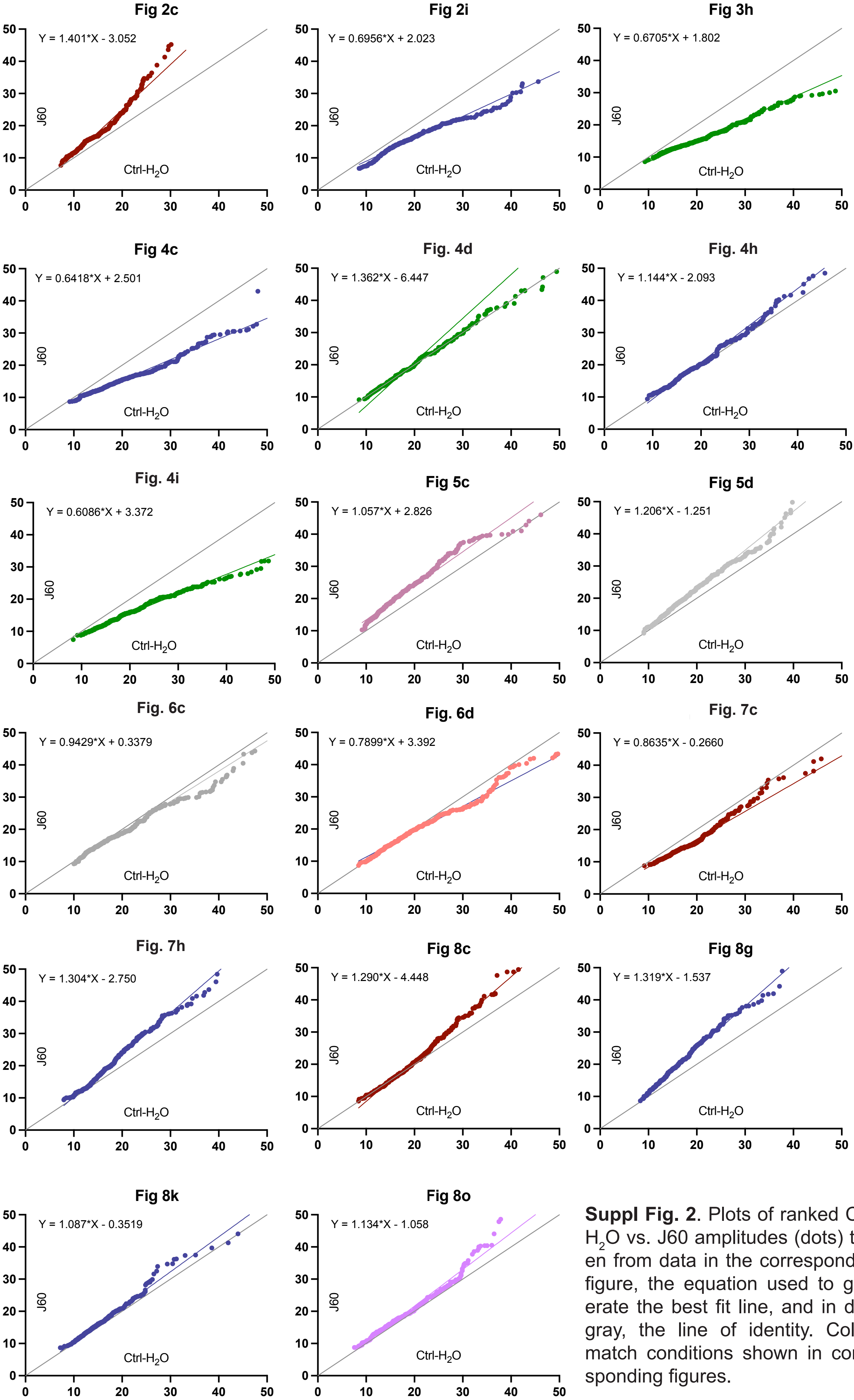


**Suppl Fig. 2**. Plots of ranked Ctrl-$H_2O$ vs. J60 amplitudes (dots) taken from data in the corresponding figure, the equation used to generate the best fit line, and in dark gray, the line of identity. Colors match conditions shown in corresponding figures.
